# A faba bean mutant with elevated stomatal conductance and increased stomatal opening

**DOI:** 10.64898/2026.12.08.772352

**Authors:** Pedro J. Aphalo, Matleena Punkkinen, Sylvain Poque, Alexey Shapiguzov, Kristiina Himanen, Hamid Khazaei

## Abstract

**Background and Aims:** Stomata play key roles in plant gas exchange, responses to environmental stresses, and therefore crop productivity. Despite their importance, stomatal regulation remains poorly characterized and understood in many field crops. Here we study the stomatal morphology and function associated with high stomatal conductance (g_s_) in a faba bean mutant (#713) compared to a known faba bean genotype with relatively low g_s_ (ILB 938/2) and a genotype with intermediate g_s_ (#191).

**Methods:** We used porometry, thermal imaging, carbon isotope discrimination (Δ^13^C), and leaf surface imprints to assess stomatal function and morphology. Stomatal responses to darkness, air vapour pressure deficit (VPD), and exogenous abscisic acid (ABA) were evaluated in three different experiments.

**Key Results:** Mutant #713 had significantly higher g_s_ than other genotypes, with a two-fold difference from ILB 938/2. Thermal imaging showed lower leaf temperatures in mutant line #713 than in the other genotypes during both day and night. Stomatal density and size did not differ significantly among the three genotypes, but pore area in #713 was nearly twice that in ILB 938/2. Δ¹³C was remarkably higher in #713 than in other genotypes. Leaf to air temperature difference decreased more steeply with increasing air VPD in mutant line #713 compared to the other genotypes during both day and night. Exogenous ABA application reduced g_s_ in all three genotypes, although the proportional reduction was smaller in #713.

**Conclusions:** The stomatal behaviour of mutant #713 is consistent with well-established relationships among stomatal opening, g_s_, leaf temperature, and Δ¹³C. This mutant is thus a valuable resource for investigating the genetic basis of stomatal regulation and studying biotic stress resistance and environmental adaptation in faba bean.

## INTRODUCTION

Stomata are specialized epidermal pores on the surfaces of leaves and stems that regulate CO_2_ and water vapour exchange between plants and the atmosphere. Through dynamic changes in aperture in response to multiple cues and signals, stomata balance carbon assimilation and transpiration and are central to plant performance and survival under diurnally and seasonally varying above- and below-ground environmental conditions (Hetherington and Woodward, 2003). Because CO_2_ and water vapour share the same diffusion path through stomata, their regulation by stomatal conductance (g_s_) is interdependent, imposing major constraints on both water and light use efficiencies (Monteith and Unsworth, 2007). As the effects of changes in g_s_ on both efficiencies are in most cases opposite, the role of stomatal regulation has been recognized as that of achieving a favourable balance between these fluxes (Cowan and Farquhar, 1977). The readiness of stomata to open or close acclimates, i.e., it is modulated by a “memory” of past stress events and favourable conditions (Frechilla *et al.,* 2004; Aphalo and Sadras, 2022). For field crops, the regulation of the opening and closing of stomata is important because stomatal responses must track the local growing conditions and its seasonal and year-to-year variation. Stomatal function provides a fast and reversible mechanism for balancing water use and carbon uptake. In contrast, slower-changing traits such as root:shoot ratio and other morphological and anatomical traits are adjusted at a much slower pace (Jones, 1987; Passioura, 2006). Obviously, dynamically regulated traits are important for adaptation and tolerance to fast changes in the environment.

Stomata exhibit strong diurnal and environmental regulation, typically closing in darkness and reducing aperture in response to increasing atmospheric evaporative demand or soil water deficit, thereby limiting transpirational water loss and contributing to the maintenance of plant water status under drought (Buckley, 2019). In the field, drought typically induces gradual stomatal closure through signalling pathways involving abscisic acid (ABA) (Wilkinson and Davies, 2010; Hsu *et al.,* 2021). A decrease in g_s_ reduces transpirational water loss but constrains carbon assimilation, creating a fundamental trade-off between water conservation and biomass accumulation, especially before and during incipient or mild drought, when photosynthesis remains active. While anatomy imposes an upper limit to g_s_ through the size, pore area and density of stomata, the sensitivity and kinetics of stomatal responses strongly influence plant drought adaptation and water use efficiency (Lawson and Vialet-Chabrand, 2019). As transpiration cools leaves, their temperature is dependent on g_s_ with temperature in turn affecting the rate of the carbon reactions of photosynthesis, the leaf-to-air vapour pressure difference, and the rate of respiration (Jones, 1999; Still *et al.,* 2019).

Faba bean was among the first plant species in which stomatal morphology and function were studied (Darwin, 1898; Fischer, 1968), and it was even considered as a model plant for such studies. A collection of 400 faba bean accessions representing the global collection showed large natural variation in stomatal morphology and function (Khazaei *et al.,* 2013). Recently, screening a faba bean diversity set (Shapiguzov *et al.,* 2026) including the Jan Sjödin mutant collection (Khazaei *et al.,* 2024) revealed genotypes differing in photosynthetic light reactions and stomatal response to abiotic stressors. One of the studied mutant lines had remarkably cooler leaves and distinct leaf morphology (e.g., drooping leaves) tentatively attributed to more open stomata. Thus, the objective of this study was to determine the basis for the cooler leaves in this genotype (#713) compared to two other genotypes, one with very low and another with typical leaf temperatures. We assessed possible differences in stomatal function and morphology via responsiveness of stomata to external ABA application, night-time darkness, and night- and day-time air vapour pressure deficit (VPD) in the three experiments.

## MATERIALS AND METHODS

### Plant material

Mutant #713 is a single plant selection from a mutation collection received from the Nordic genebank (NordGen, Alnarp, Sweden) in August 2023. Mutant screening was done based on single plants grown in 4 L pots in a controlled-climate insect-proof greenhouse within the Viikki Plant Growth Facilities, University of Helsinki, Finland. Initial observations identified a single plant with an off-type phenotype, exhibiting drooping leaves under non-stress growing conditions (**Figure 1**). Seeds were harvested from this plant, and its descendants were self-pollinated for three generations. The phenotype remained consistent across these generations. Mutant #713 was included in faba bean screening experiments to investigate stomatal function, photosynthetic light reactions, and ozone (O_3_) stress responses (Shapiguzov *et al.,* 2026). Among 196 faba bean genotypes, mutant line #713 had the lowest leaf temperature and the highest leaf tissue damage under O_3_ exposure. For this experiment we used #713/1/3 pedigree seeds.

**Figure 1.**
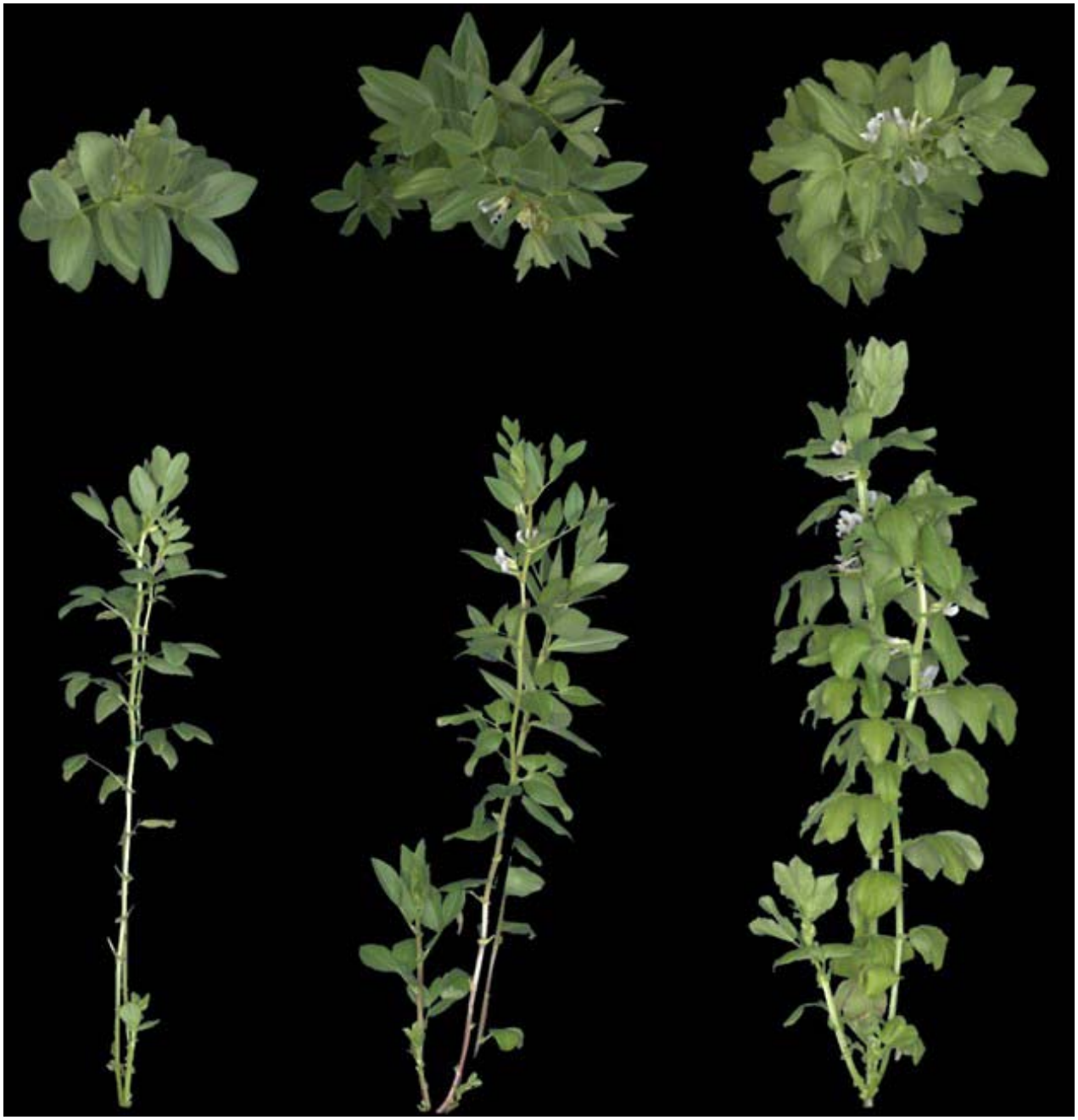
Top and side views of ILB 938/2 (left), #191 (middle), and #713 (right) at the flowering stage.

ILB 938/2 is a selection from ig 12132 (doi:10.18730/60FD2; https://www.genesys-pgr.org/10.18730/60FD2). It is a well-characterized faba bean accession from the Andean region of Colombia and Ecuador with resistance to multiple biotic and adaptation to abiotic stresses (Khazaei *et al.,* 2018). Previous studies confirmed that ILB 938 had very low g_s_ and high leaf temperature under non-stress growing conditions across independent studies (e.g., Khan *et al.,* 2007; Khazaei *et al.,* 2014; Khazaei *et al.,* 2019). It is also included in the faba bean pan-genome panel (Auvinen *et al.,* 2023). Genotype #191/3 is a large-seeded genotype having wild-type g_s_ in our previous studies (unpublished results). For this experiment we used #191/3 pedigree seeds.

### Experiment 1 – Validation of elevated g_s_ of mutant #713

To test whether the differences in leaf temperature observed by Shapiguzov *et al*. (2026) were associated with measurable differences in g_s_, we grew eight replicates of each genotype in Aralab growth chambers under well watered conditions. Seeds were sown in black plastic pots (8 × 8 × 8 cm, approximately 0.6 L) filled with a 1:1 mixture of peat (Karkea Ruukutusseos, WR8014, Kekkilä Oy, Vantaa, Finland) and vermiculite containing all essential nutrients. Plants were grown in Aralab chambers (FITOCLIMA BIO, D1200) under cool-white fluorescent lamps (L 18W/840 LUMILUX, OSRAM, 18 W, 4000 K), with a photoperiod of 16 h of light (7:00-23:00) and 8 h of darkness, day/night temperatures of 21 °C/19 °C (±1 °C), day/night relative humidity (RH) of 60%, and a PPFD of ∼ 250-300 μmol m⁻² s⁻¹ at canopy level. Stomatal conductance was measured in two fully expanded leaflets per plant in 8-week-old seedlings using a diffusion porometer (SC-1 Leaf Porometer, Meter Group, München).

### Experiment 2 – Controlled growing conditions and phenotyping system

#### Growing conditions

For this experiment, 12 biological replicates were used for each of the genotypes. Plants were grown individually in 2 L plastic pots filled with peat-based potting mix (Karkea Ruukutusseos, WR8014, Kekkilä Oy, Vantaa, Finland). Non-destructive, continuous monitoring of plant growth and physiology was conducted at the National Plant Phenotyping Infrastructure (NaPPI), located at the Viikki Campus of the University of Helsinki. The experiment was performed using the PlantScreen Compact System (Photon Systems Instruments, PSI, Drásov, Czech Republic), integrated within a controlled-environment FytoScope walk-in growth chamber. This system features an automated conveyor belt that transports plants between a growing compartment and dedicated imaging cabinets and enabled simultaneous growth and monitoring of 18 trays, each accommodating two pots, each containing one plant. During the growth period, the FytoScope walk-in chamber was programmed to a 16-h photoperiod (06:00-22:00), with day/night temperatures of 22 °C /16 °C and illumination inside PlantScreen Compact System growing compartment provided by white LED panels above the plants. Three sequential growth-condition stages were applied: Stage 1 (16-17 days after germination, DAG), with 400 µmol m⁻² s⁻¹ PAR and RH of 70%; Stage 2 (21 DAG), with RH reduced to 50%, and Stage 3 (22 DAG), with PAR increased to 600 µmol m⁻² s⁻¹.

#### VPD treatments

Air VPD, the difference between the saturation and actual vapor pressure of air, was used here as a measure of the atmospheric drying power acting on the leaf. Air VPD was calculated from logged chamber air temperature and RH using the Tetens saturation-vapor-pressure equation (Allen *et al.,* 1998):

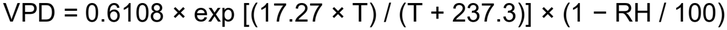

where T is air temperature (°C), RH is relative humidity (%), and air VPD is expressed in kPa.

Two levels of air VPD were imposed during the diurnal imaging series, by holding the day/night temperature programme constant (22 °C day /16 °C night) while varying chamber RH. During Stage 1, RH was maintained at approximately 70%, giving an air VPD of approximately 0.40 kPa at night and 0.69 kPa during the day. During Stage 2, RH was reduced to approximately 50% and remained at that level during Stage 3, giving an air VPD of approximately 0.92 kPa at night and 1.43 kPa during the day – roughly double that of Stage 1.

#### Imaging schedule

RGB and thermal infrared (TIR) imaging were performed daily at subjective midday (14:00) from 1 to 16 days after germination (DAG). Night-time thermal imaging was additionally conducted at 6, 9, 13, and 16 DAG. At the end of the primary growth period (Stage 1), a diurnal imaging series was carried out to capture thermal dynamics across the full day-night transition. Images were acquired soon after the start of the photoperiod (07:30), before subjective midday (12:00), after subjective midday (16:00), before photoperiod end (20:00), and before photoperiod start (04:00 of the following day). A second diurnal imaging series was conducted during Stage 2 under identical temperature settings. Daytime measurements were acquired soon after the start of the photoperiod (08:00), before subjective midday (12:00), after the subjective midday (16:00), before photoperiod end (20:00), and before photoperiod start (04:00; following day). During Stage 3, a final diurnal imaging series was performed. Images were acquired soon after the start of the photoperiod (09:30), before subjective midday (13:30), after subjective midday (17:30), before photoperiod end (21:30), and before photoperiod start (05:30 of the following day; see Table S1). Each imaging round took approximately 9-10 minutes to complete, so the time points above are accurate to within that margin.

### Measurements

#### Thermal infrared imaging

Leaf surface temperature, used as a proxy for transpiration rate and stomatal regulation, was measured by thermal infrared (TIR) imaging using a FLIR A615 camera (FLIR Systems, Wilsonville, OR, USA) at a resolution of 640 × 480 pixels in plants briefly maintained in darkness as part of the automated phenotyping schedule in the dark acclimation chamber. Minimum, maximum, and mean temperatures were determined for a circular region of interest centred on young, fully expanded leaves using ImageJ.

Leaf surface temperature was also measured by thermal infrared (TIR) imaging using an Optris PI 450 camera (Optris, Berlin) and the PIX Connect program (Optris) to capture sequential images of plants in the growing space at a resolution of 382 × 288 pixels, in the light or in darkness, depending on the time of day, and at two different air VPD and two PAR irradiances. Leaf temperatures were extracted from manually selected circular regions using PIX Connect at two predetermined positions: the youngest fully expanded leaf and a leaf two or three nodes below.

#### Stomatal conductance

g_s_ was also measured as described in Experiment 1.

#### Carbon isotope discrimination

Leaf samples from 8-week-old seedlings were collected and dried at 60 °C for 48 hours in an oven. Dried leaves were crushed in paper bags and approximately 0.4 mg of material was weighed into tin capsules, crimped and analysed by EA-IRMS (GSL Elemental Analyser and 20-22 IRMS, both by Sercon Ltd.). The data were normalized using the following reference materials: IAEA-C7 (δ^13^C=-32.15 ‰), lactose (in-house reference, δ^13^C=-24.7 ‰), sucrose (in-house reference, δ^13^C=-12.2 ‰) and USGS-41a (δ^13^C=36.55 ‰). Measurement precision was ±0.1 ‰ based on multiple analyses (n=3) of a quality control material (IAEA-CH3, measured δ^13^C=-24.75 ‰, expected value -24.72 ‰).

Carbon isotope discrimination (Δ^13^C, ‰) was calculated from leaf carbon isotope composition using the following equation:

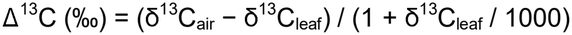

where δ^13^C_air_ and δ^13^C_leaf_ are the isotope compositions of atmospheric CO_2_ and leaf tissue, respectively (‰). δ^13^C_air_ was assumed to be −8‰ (Farquhar *et al.,* 1989).

#### Stomata microscopy measurements

Stomatal density and size were measured on the middle part of the abaxial surfaces of fully expanded leaflets of faba bean seedlings. Leaf impressions were taken with Xantopren and its activator (Heraeus Kulzer GmbH, Germany), after which a thin layer of clear nail polish was applied to the impressions to create replicas. These imprints were used for microscopic observations of stomata (Leica DMLB microscope with an attached ICC50W camera, Ernst Leitz Wetzlar GmbH, Heerbrugg, Switzerland). Stomatal density was calculated from at least three image fields covering1218 × 914 µm (250 × magnification), and stomatal size was measured at 500 × magnification and converted to μm for eight stomata on the same leaflet samples that were used for stomatal density measurements. Samples were taken from all replicates. The areas for whole stoma as well as of stomatal pores were calculated by manually selecting the areas that these features cover.

### Experiment 3 – External ABA application response assay

To study the response of stomata to exogenous ABA, we conducted an experiment under the same growing conditions and type of chambers as Experiment 1. For this experiment, plants were grown in Aralab chambers (FITOCLIMA BIO, D1200) under white LED light (LED TUBE T5, 4000 K, Ledvance) providing PPFD of approximately 350-400 μmol m⁻² s⁻¹ at canopy level. The three faba bean genotypes were grown with eight replicates per genotype and subjected to two treatments: ABA or mock spray, as described below, at the 8-week-old seedling stage. Following the treatments, g_s_ and stomatal morphology were measured according to the protocols described in the preceding sections.

#### ABA application

For treatments with abscisic acid, 10 µmol or 100 µmol (+)-cis-trans-abscisic acid (Duchefa Biochemie) was dissolved in Milli-Q water supplemented with 0.05 % Tween-20 (Sigma-Aldrich) and sprayed onto plants at the end of the dark period, approximately 5 mL per plant. For controls, analogous spraying was performed with Milli-Q water supplemented with 0.05 % Tween-20. Plants were sprayed outside of growth cabinets and returned once the spraying was finished for each tray of plants.

#### Statistical analysis

Because plant pots were arranged in trays in all experiments, mixed-effects models were used to analyse the data, with tray as the grouping factor. When the experimental design was factorial, such as ABA applications across genotypes, this was taken into account with interaction terms included in the models. Pairwise comparisons, as shown in figures, had *P*-values corrected using Tukey’s honestly significant difference method. We used R 4.6.1 (R Core Team, 2026) with package ‘nlme’ (Pinheiro *et al.,* 2026) for statistical analyses and with packages ‘ggplot2’ (Wickham, 2016), ‘ggpp’ and ‘ggpmisc’ (Aphalo, 2026) for plotting. The confidence bands for the prediction from the fitted mixed effects model were obtained by bootstrapping (n=999, function boot_lme()) with package ‘nlraa’ (Miguez, 2025).

## RESULTS

### Experiment 1 – Elevated stomatal conductance in mutant #713

Mutant #713 had significantly higher g_s_ than #191 and ILB 938/2 (**Figure S1**). Mutant line #713 had about 2-fold higher g_s_ compared to ILB 938/2.

### Experiment 2 – Image-based phenotyping

In **Figure 2** the leaf to air temperature difference in darkness is plotted against the water pressure difference in the air, separately for day and night. A steeper slope indicates higher leaf water conductance, of which stomatal conductance is in most cases the main component. The steepness of the regression lines differed between the three genotypes both during the day (Genotype × VPD, *P*<0.0001, ratio among slopes 1 : 1.8 : 2.5) and at night (Genotype × VPD, *P*<0.0001), with the steepness increasing from ILB 938/2 to #191, and from #191 to #713. Leaf to air temperature difference became more negative with increasing leaf to air vapour pressure difference in all three fitted relationships (**Figure S2**).

**Figure 2.**
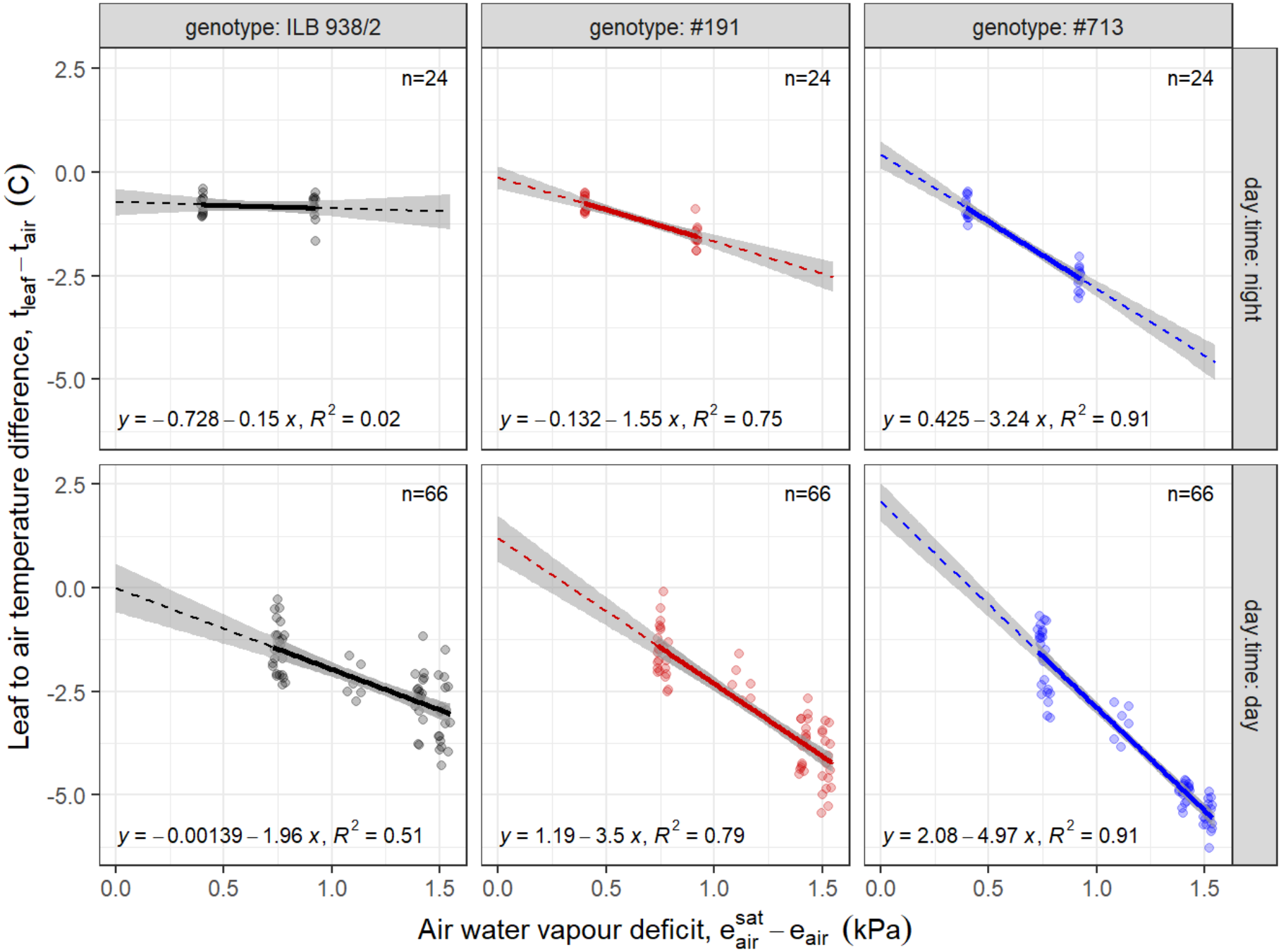
Leaf to air temperature difference plotted against ambient air water vapor deficit in faba bean genotypes ILB 938/2, #191, and mutant #713. Leaf temperatures were measured by thermal imaging in darkness in a controlled-environment phenotyping facility (Experiment 2). Fitted linear regressions and 95% confidence bands. Primary data for leaf temperature and ambient conditions are provided in Table S1.

Mutant #713 had visibly cooler leaves than other genotypes (**Figure 3**). Large differences in temperature between genotypes remained in the light (*P*<0.0001), but leaves were warmer than the air in ILB 938/2 and #191 and similar in temperature to the air in genotype #713, while in darkness leaves were cooler than the air. Differences between temperature of the youngest fully expanded leaves and those two to three nodes lower depended on the genotype (Genotype × Position, *P*=0.0001) (**Figure S3**).

**Figure 3.**
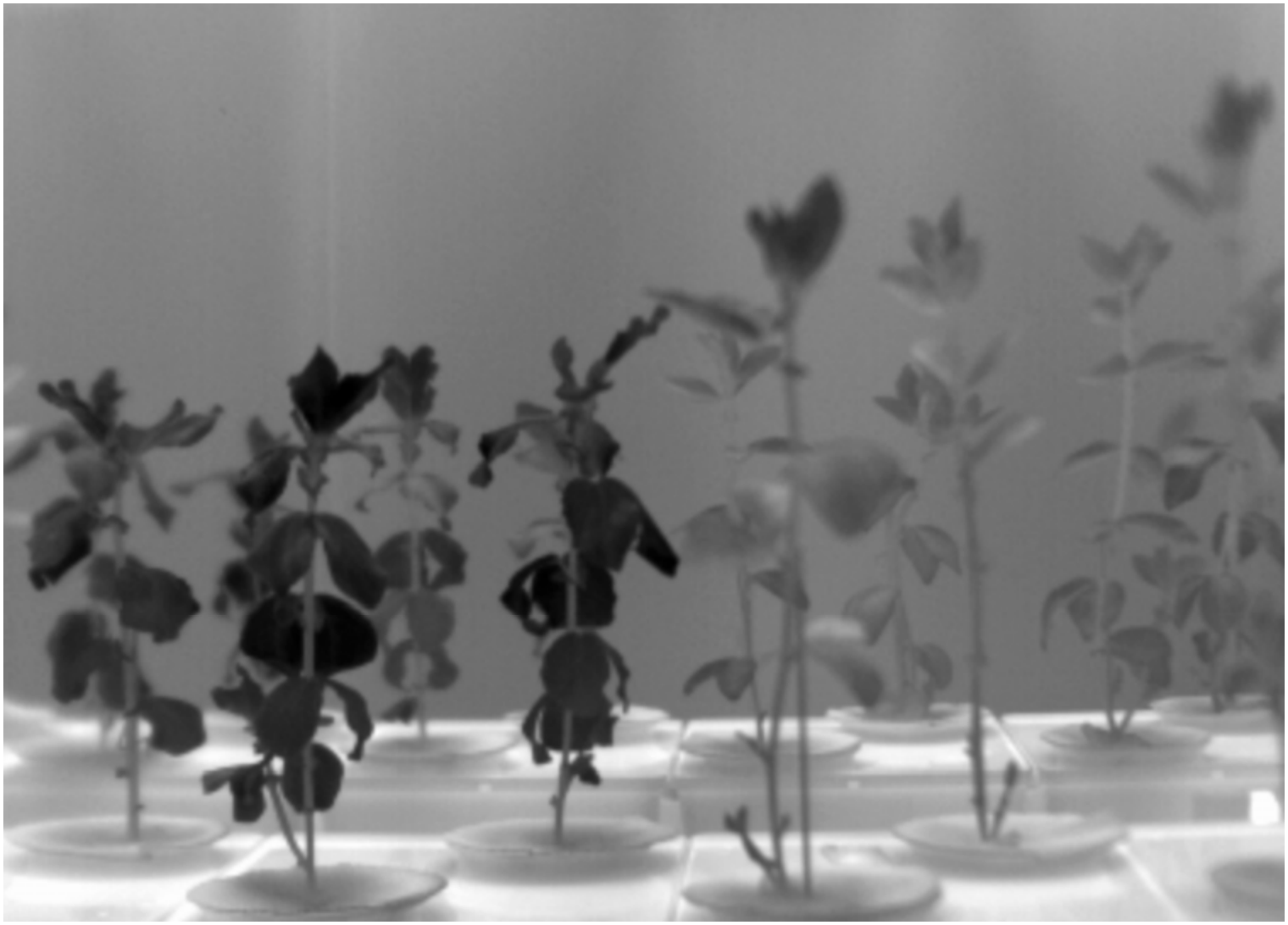
Thermal infrared image of faba bean plants showing lower leaf temperatures in genotype #713 (darker plants on front left) compared with ILB 938/2 (lighter plants on the front right) during daytime. Darker shades indicate lower temperatures. The temperature of conveyor is at around 30 °C and leaves of mutant #713 at 19 °C. Measurements were obtained by thermal imaging under a PAR irradiance of 400 µmol m^-2^ s^-1^ from white LEDs, an air temperature of 21.5 °C, a VPD of 1.33 kPa, and RH of 70% (Experiment 2).

g_s_ values measured in the light were overall consistent with the differences in temperature described above (**Figure 4**, Genotype *P*=0.0004, Date *P*=0.0817, for Genotype × Date, *P*=0.4238). The same genotype ranking was observed on both measurement dates. Mutant #713 had the highest g_s_, #191 was intermediate, and ILB 938/2 had the lowest. Median g_s_ was lower in all three genotypes on the second date, but the differences in ranking were maintained (**Figure 4**).

**Figure 4.**
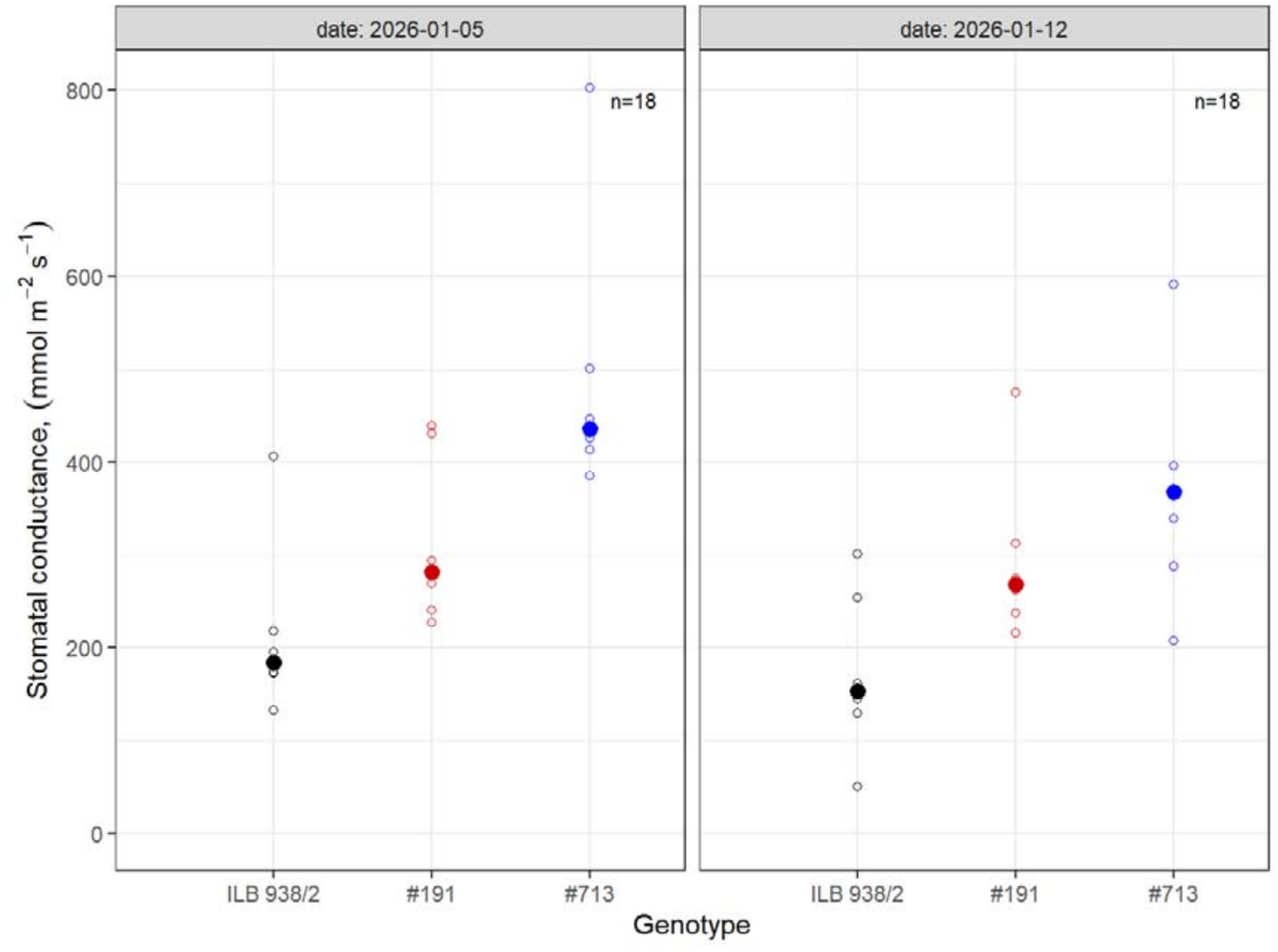
Stomatal conductance in the light in faba bean genotypes ILB 938/2, #191, and mutant #713, measured using a porometer on two different days (Experiment 2). Tray medians and overall medians are shown.

Total stomatal density across both leaf surfaces was similar among the three genotypes (**Figure 5**, *P*=0.570). The relative distribution of stomata between the adaxial and abaxial surfaces also did not differ significantly among the genotypes (**Figure 5**, *P*=0.077).

**Figure 5.**
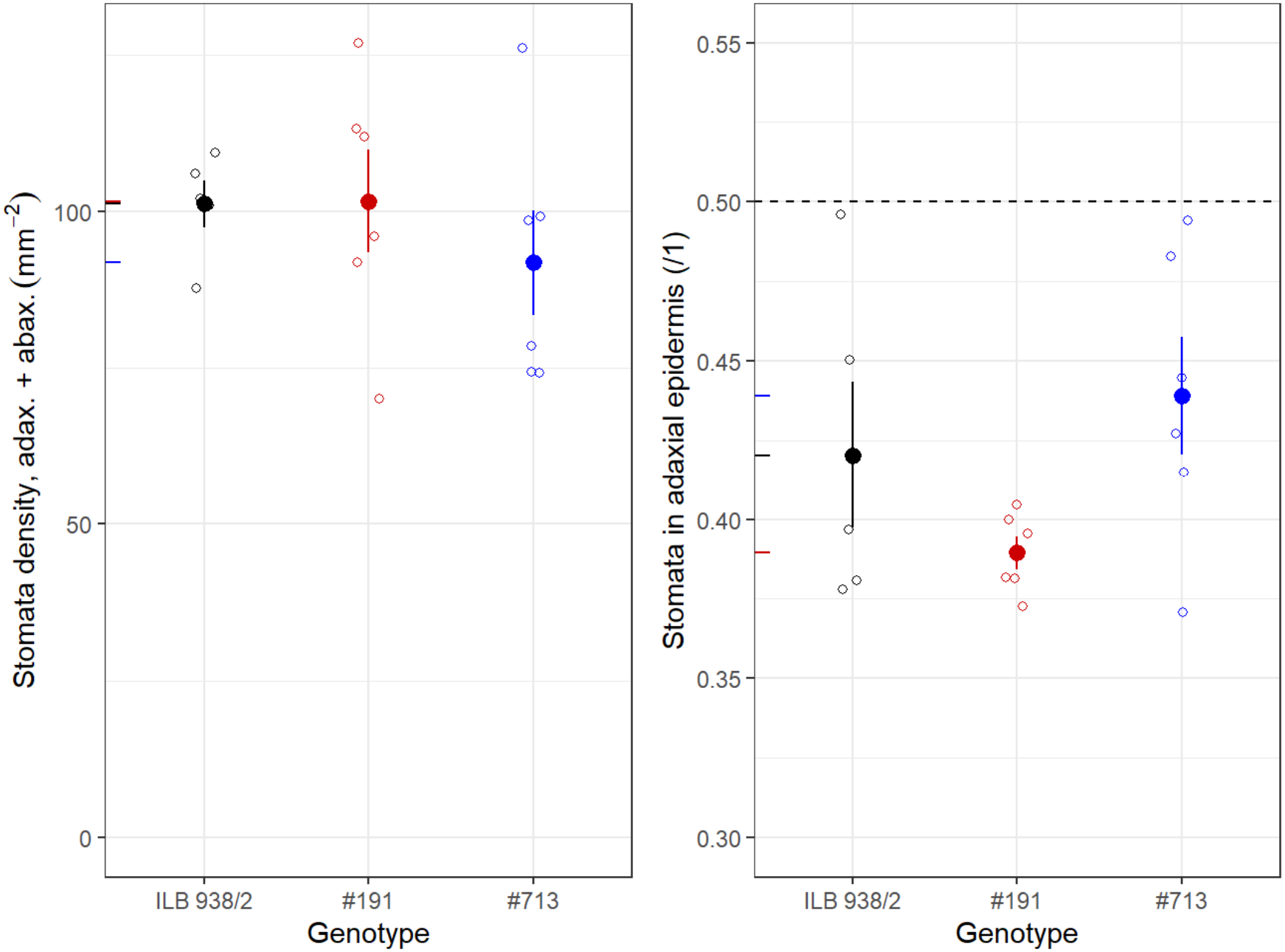
Stomatal density on the adaxial and abaxial leaf surfaces of the faba bean genotypes ILB 938/2, #191, and mutant #713, measured by microscopy of leaf-surface imprints from fully expanded leaflets (Experiment 2). Means (filled symbols) and their standard errors (bars) shown. Abbreviations: adax, adaxial leaf surface; abax, abaxial leaf surface.

Stomatal size, measured as the area enclosed by the outer edges of the guard cells, did not differ significantly among the three genotypes (**Figure 5**, *P*=0.490). In contrast, stomatal pore area differed significantly among the genotypes (**Figure 6**, *P*=0.020), with pores in mutant line #713 nearly twice as large as those in ILB 938/2.

**Figure 6.**
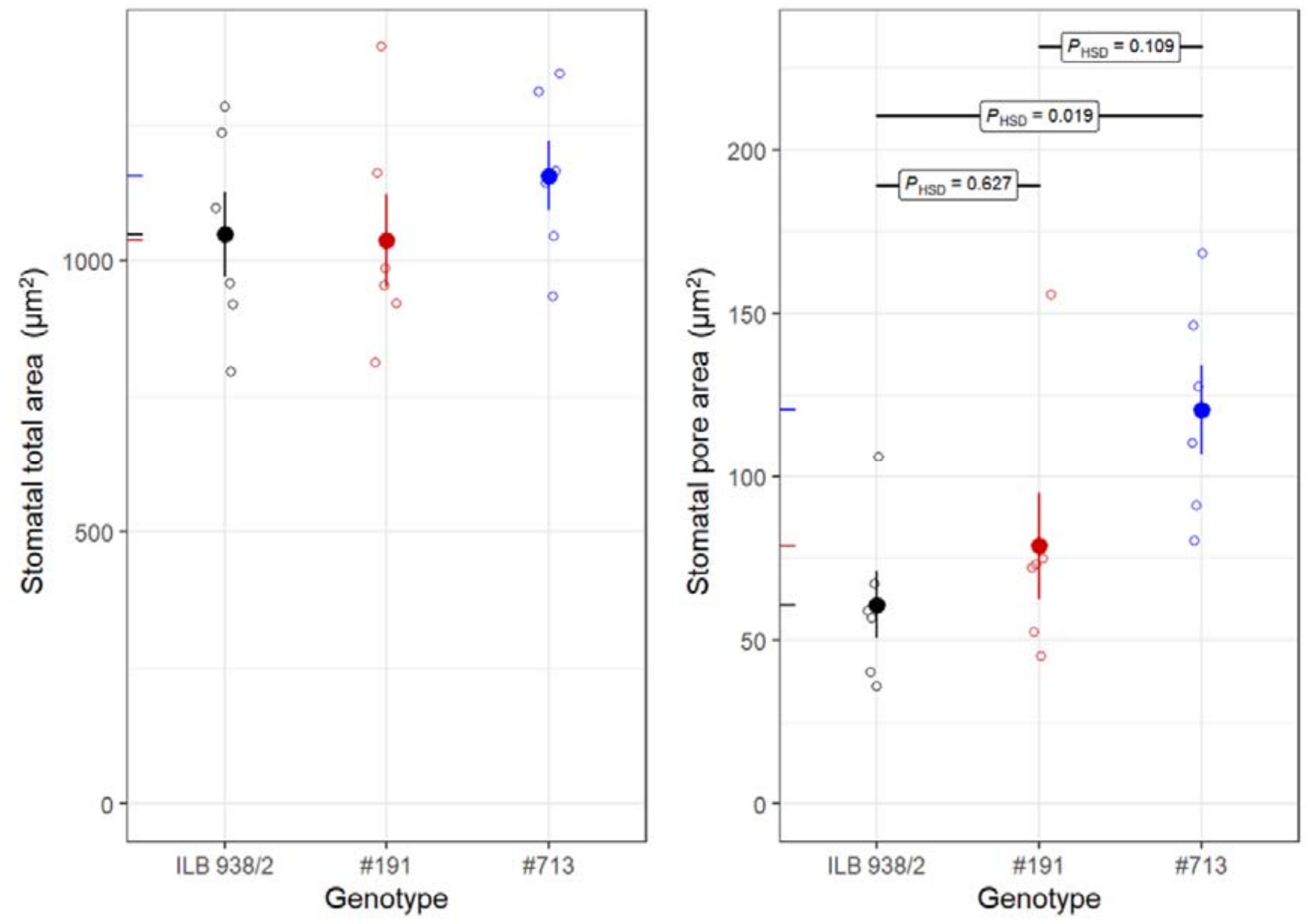
Stomatal size and pore area in faba bean genotypes ILB 938/2, #191, and mutant #713, measured by microscopy of leaf-surface imprints from fully expanded leaflets (Experiment 2). Stomatal size represents the area enclosed by the outer edges of the guard cells and pore area represents the stomatal opening. Means (filled symbols) and their standard errors (bars) shown.

Carbon isotope discrimination in whole-shoot biomass differed significantly among the genotypes (**Figure 7**, *P*<0.0001). Mutant line #713 had notably higher discrimination against ^13^C than both #191 and ILB 938/2. Although ILB 938/2 had lower g_s_ than #191, the Δ^13^C difference between these genotypes was not significant.

**Figure 7.**
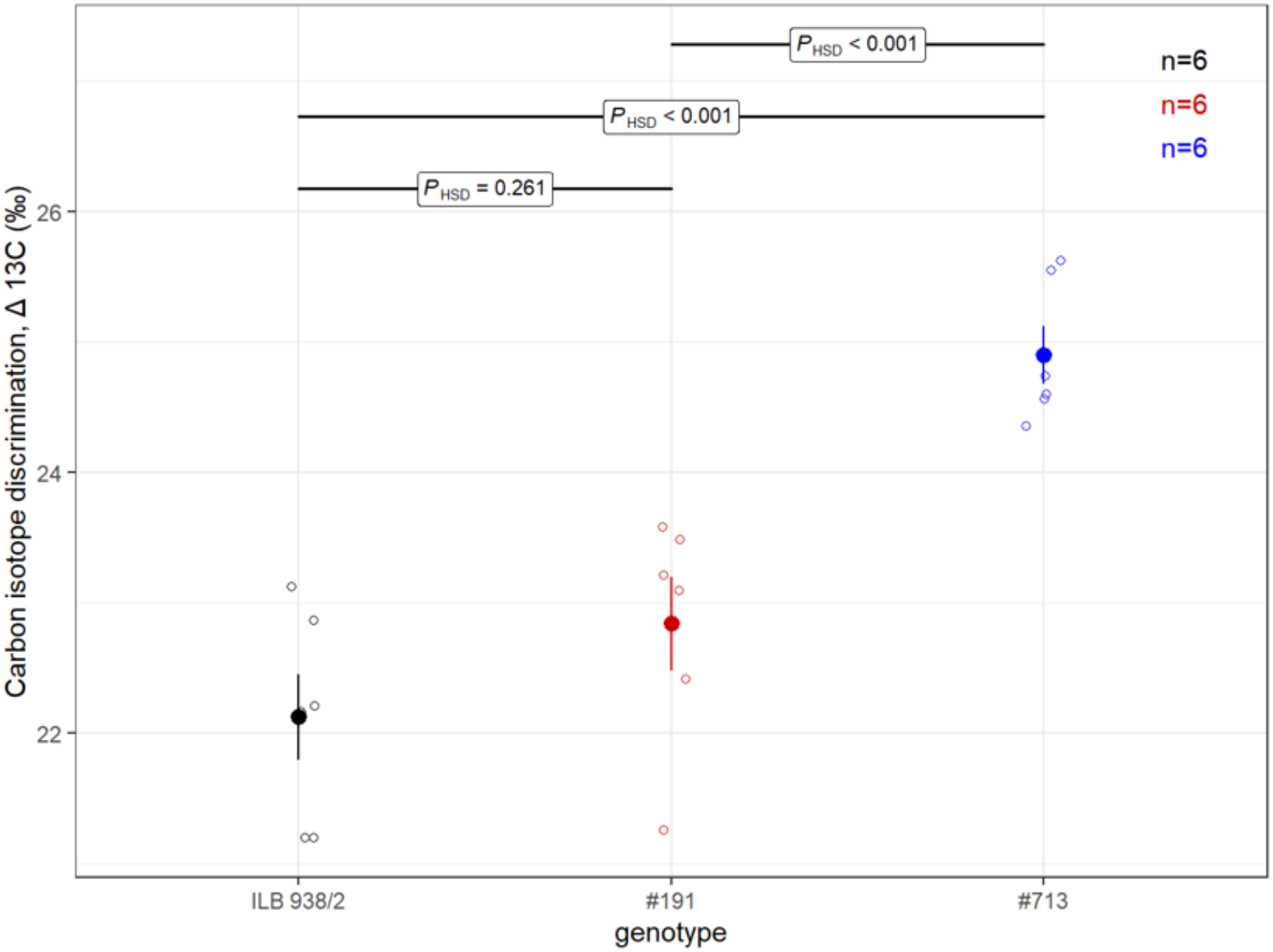
Carbon isotope discrimination (Δ^13^C, ‰) in faba bean genotypes ILB 938/2, #191, and #713, calculated from the carbon isotope composition of leaf tissue collected from eight-week-old seedlings (Experiment 2). Means (filled symbols) and their standard errors (bars) shown.

### Experiment 3 – Abscisic acid treatment experiment

Stomata in mutant line #713 did not close at night and in the light were more open than in the other genotypes. This raised the question of whether stomata in #713 are non-functional, or whether the difference is quantitative. To address this, we treated plants with two different doses of ABA (10 and 100 µM). The response of g_s_ to a single ABA application was very small (**Figure 8**, ABA application, *P*=0.270; ABA × Genotype, *P*=0.890). Stomatal conductance decreased clearly only after the second application of ABA in the second day (**Figure 8**, ABA, *P*=0.001). There was little difference in the magnitude of the response among the genotypes in absolute conductance (ABA × Genotype, *P*=0.510). All three genotypes had decreased stomatal conductance after the second application, but mutant #713 seemed to respond only to a higher concentration of ABA. However, relative to the g_s_ in its control, the response of mutant #713 was smaller because overall g_s_ was higher.

**Figure 8.**
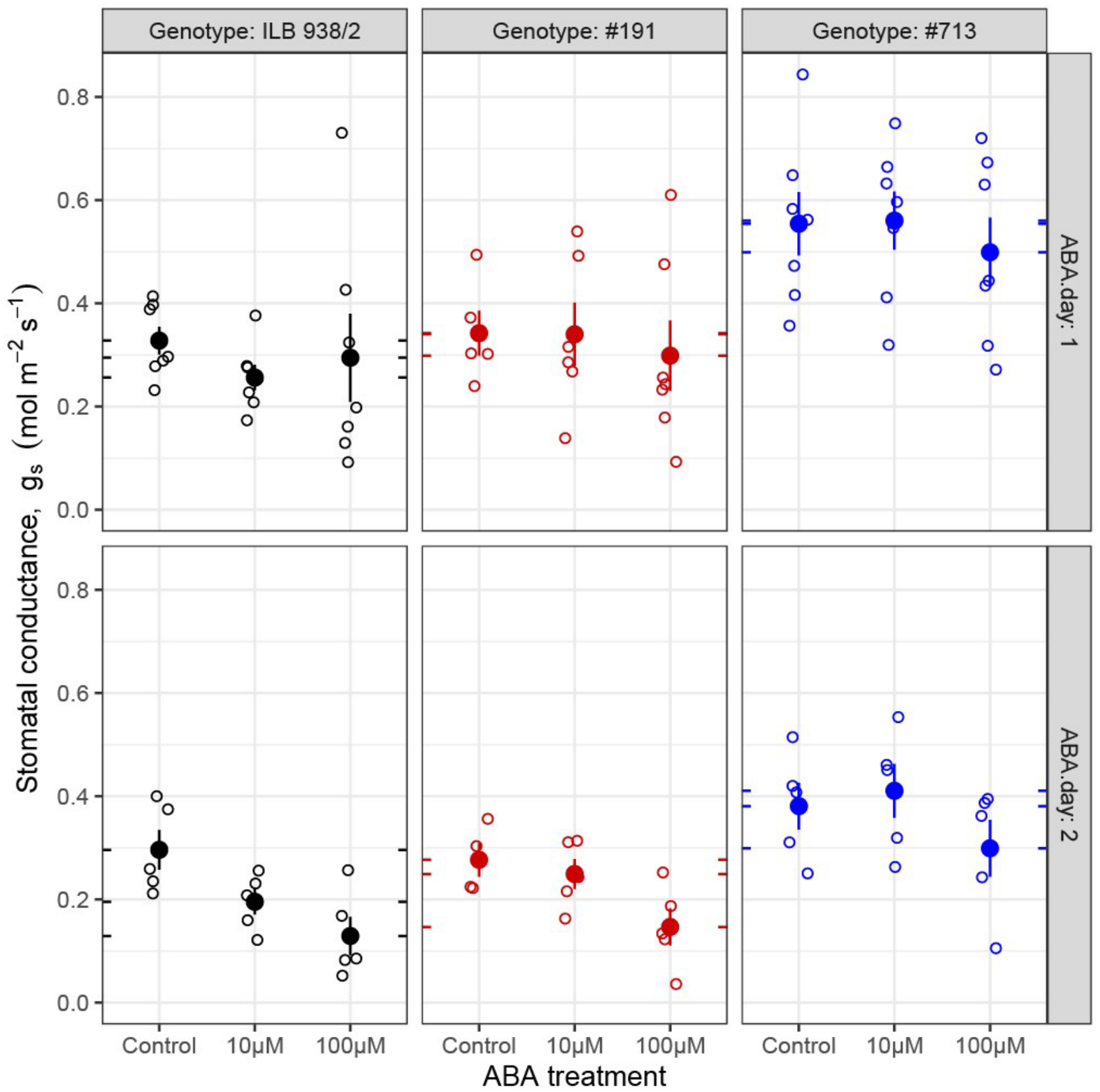
Stomatal conductance (g_s_) measured after a single or repeated foliar application of abscisic acid (ABA) at two concentrations in faba bean genotypes ILB 938/2, #191, and mutant #713 (Experiment 3). Means (filled symbols) and their standard errors (bars) shown.

## DISCUSSION

Our results showed that the cool leaves of faba bean mutant #713 were associated with high g_s_ and larger stomatal apertures. Across three experiments conducted in this study, mutant #713 consistently showed higher g_s_ than other genotypes. Thermal imaging revealed lower leaf temperatures in mutant #713 than in the other two genotypes during both day and night, while Δ^13^C supported a longer-term difference in stomatal opening among the genotypes. Stomatal density and size did not differ significantly among the studied genotypes, suggesting that the higher g_s_ in mutant #713 may reflect differences in stomatal opening and pore area rather than in the number or size of stomata. g_s_ decreased after exogenous ABA application in mutant #713, suggesting that the stomata retained responsiveness to ABA despite tending to stay more open. These findings make mutant #713 a unique faba bean genotype for investigating the genetic and physiological basis of stomatal regulation in faba bean.

A mutant with impaired stomatal closure has previously been reported in faba bean. Iwai *et al*. (2003) reported a faba bean mutant *fia* (fava bean impaired in ABA-induced stomatal closure), which wilted under strong light and high temperatures. The *fia* mutant stomata did not close in response to external ABA at concentrations up to 1 mM or to elevated CO_2_ but retained a closure response to increased external Ca^2+^. In contrast, g_s_ in #713 decreased after the second exogenous ABA application, indicating that responsiveness to externally supplied ABA was retained. This differs from the reported response of *fia* but does not establish whether or not the two lines share similar defects in stomatal behaviour, particularly because the experiments were performed under different growing conditions and seeds of *fia* were unavailable to us for a direct comparison. Different responses to ABA have also been reported in other crop species mutants. For example, barley (*Hordeum vulgare*) *cool* mutant was insensitive to 1 mM ABA despite apparently unchanged stomatal morphology and density (Raskin and Ladyman, 1988). External ABA application induced stomatal closure and reduced transpiration in the ABA-deficient tomato (*Solanum lycopersicum*) mutant *flacca* (Bradford, 1983).

Tal (1966) reported greater night-time transpiration and wider stomatal apertures in tomato *flacca*, *sitiens*, and *notabilis*. Unlike #713, however, these mutants also showed increased stomatal density and greater variation in stomatal size. In rice (*Oryza sativa*), the *slac1* mutant, deficient in a guard-cell anion channel involved in stomatal closure, had cooler leaves, higher g_s_, and higher photosynthetic rates than wild-type plants under well-watered greenhouse conditions (Kusumi *et al.,* 2012). A relevant comparison in another grain legume is the ABA-deficient *wilty* mutant of pea (*Pisum sativum*), which carries a mutation affecting the xanthoxin dehydrogenase step of ABA biosynthesis. When air VPD doubled, this mutant showed neither an increase in foliar ABA nor stomatal closure (McAdam *et al.,* 2015). The rice and pea examples show that impaired closure can result from defects in guard-cell ion transport or ABA biosynthesis. Although #713 responded to applied ABA, it may still be deficient in ABA biosynthesis or response. Measurements of foliar ABA and genetic analysis would help to distinguish these possibilities in mutant #713.

Earlier work showed the effects of ABA and water stress on stomata in faba bean (Davies, 1978). Experiments in other species showed that stomatal sensitivity to ABA depends on plant water status (Tardieu and Davies, 1992). In our experiment, a decrease in g_s_ was observed only after the second ABA application. There was no clear response to the first application and no evidence that this differed among genotypes. The decrease after the second application suggests that #713 retained responsiveness to externally supplied ABA but does not establish whether the mutant’s endogenous ABA supply or sensitivity was altered. Distinguishing these possibilities will require measurements of foliar ABA and stomatal responses across application protocols and plant water states, as well as direct comparisons of #713 with other established faba bean stomatal mutants such as *fia*.

Remarkably higher Δ¹³C in mutant line #713 suggests that its high gas exchange persisted throughout the plant development, which is consistent with higher g_s_ and its cooler leaves in #713 across the measurements. In C_3_ plants, discrimination reflects the balance between CO_2_ supply through stomata and its assimilation, rather than g_s_ alone (Farquhar *et al.,* 1989). Earlier work in faba bean showed that genotype ILB 938/2 had low Δ^13^C and g_s_ as well as warmer leaves (Khan *et al.,* 2007; Khazaei *et al.,* 2014). The contrasting combination in #713, higher Δ^13^C and g_s_, together with cooler leaves, is consistent with greater water loss relative to carbon gain. Field experiments in faba bean also found relationships between isotope-derived and gas-exchange estimates of water-use efficiency in most genotypes, although the estimates differed systematically (Muktadir *et al.,* 2022). These findings support the Δ^13^C results as complementary evidence for the #713 phenotype, although photosynthesis was not measured directly.

Tendency of #713 to maintain greater stomatal opening does not, on its own, establish how this genotype will perform under environmental stress conditions. For example, crop performance in water-limited environments depends not only on the efficiency of carbon gain, but also on water capture and the timing of water use during development (Passioura, 2006; Ribichich *et al.,* 2020). Greater g_s_ may support carbon uptake and leaf cooling when water is available, whereas sustained water loss, particularly at night, could become disadvantageous as soil water declines. A few plants of mutant #713 grown under irrigated field conditions in Helsinki, Finland, in summer 2025 and all produced seeds. Comparing the genotypes under progressive soil drying would help to determine how the open-stomata phenotype affects plant water status, carbon assimilation, and recovery after stress.

A separate question concerns defence against pathogens that enter through stomata. In *Arabidopsis*, for example, recognition of bacterial signals triggers stomatal closure that restricts invasion, while pathogenic bacteria can overcome this defence by inducing reopening (Melotto *et al.,* 2006). Studies in crops also support a role for stomatal regulation in defence against pathogens. For example, tomato *wrky22* and *wrky25* knockout mutants showed impaired pathogen-induced stomatal closure and weakened immune responses against *Pseudomonas syringae* pv. *tomato* (Ramos *et al.,* 2023). In wheat, *Stb16q*-mediated resistance restricted stomatal penetration by an avirulent *Zymoseptoria tritici* isolate and was accompanied by transient stomatal closure (Battache *et al.,* 2022). During our experiments, we also observed that mutant line #713 appeared more susceptible to powdery mildew and other stomata-penetrating pathogens compared to other faba bean genotypes, although whether this susceptibility is related to its altered stomatal regulation remains unknown. Whether mutant #713 retains the pathogen-induced closure response is unknown. Its response to applied ABA showed that g_s_ could decrease but does not establish that stomatal immunity is intact. Comparing the responses of #713, ILB 938/2, and #191 to microbial signals and foliar infection would help to determine whether altered stomatal regulation affects defence as well as water use strategies.

Mutant line #713 is a valuable source for genetic studies of stomatal regulation in faba bean. Crosses have already been made between #713 and each of ILB 938/2 and #191, and mapping populations are currently being developed to study the genetic mechanisms controlling stomatal opening in faba bean. Previous work identified genomic regions for stomatal morphology and function in faba bean (Khazaei *et al.,* 2014), although the source of variation was ILB 938/2 and a wild type faba bean for stomata traits. Using #713 will bring new insights into the understanding of stomatal behaviour in this species, under controlled and stress conditions. These genetic populations will also allow us to examine the genetic control of Δ^13^C, and test whether night-time opening and responsiveness to applied ABA segregate together. Future studies should examine responses to different light intensities while accounting for growth conditions, as the blue-light-specific opening response of faba bean stomata acclimates to the growth environment, whereas red-light-stimulated opening was similar between growth-chamber- and greenhouse-grown plants (Frechilla *et al.,* 2004). In faba bean, Yera *et al*. (1986) found that leaf inversion reversed the incident light levels at which stomata on the two surfaces reached maximum conductance, while total leaf conductance remained similar at a given light level. This is relevant to #713 because its drooping leaves may alter illumination of the two surfaces and complicate interpretation of conductance and leaf temperature under light. Controlling leaf orientation and measuring stomatal function on both surfaces would help to separate light-dependent effects from other differences in stomatal regulation (Mott and Peak, 2018). Concurrent measurements of CO_2_ assimilation, intercellular CO_2_, and g_s_ would help determine whether the light responses of mutant line #713 reflect altered stomatal regulation, photosynthetic responses, or both. Genetic mapping studies along with relevant physiological measurements should help to clarify the basis of the #713 phenotype and its consequences for carbon uptake and water loss.

## CONCLUSIONS

Here, we introduced and characterised a putative faba bean stomatal-regulation mutant with a tendency towards greater stomatal opening. We used morphological and physiological measurements to characterise the stomatal morphology and behaviour of #713 relative to two other faba bean genotypes with smaller stomatal apertures. Data on stomatal morphology, gas exchange, and Δ^13^C clearly confirmed the tendency of mutant #713 to keep stomata more open. The phenotype therefore reflects a tendency towards greater stomatal opening rather than a complete inability to respond to stomatal closing signals. These findings introduce #713 as a unique genetic resource for studying the genetic and physiological basis of stomatal regulation and its potential relevance to breeding for biotic resistance and abiotic adaptation in faba bean and other legume crops.

## ACKNOWLEDGEMENTS

We thank Tuija Hytönen and Katri Mirjami Leino (Natural Resources Institute Finland) for their support during the experiments and Elina Sahlstedt (Natural Resources Institute Finland) for the carbon isotope discrimination analysis. We also thank Dr. Ulrika Carlson-Nilsson (NordGen; Alnarp, Sweden) for providing seeds from the Jan Sjödin faba bean mutant collection. We thank Professor Ian Dodd (Lancaster University, United Kingdom) for his valuable suggestions on this work.

## AUTHOR CONTRIBUTIONS

P.A.: conceptualization, supervision, data analysis and visualization, writing original draft and editing; M.P.: data collection and curation, writing—review and editing; S.P.: data collection and curation, writing—review and editing; K.H.: supervision, writing—review and editing; A.S.: conceptualization, data collection and curation, supervision, formal analysis, writing— review and editing; H.K.: conceptualization, funding acquisition, supervision, formal analysis, writing—original draft and editing.

## REFERENCES

Allen RG, Pereira LS, Raes D, Smith M. 1998. Crop evapotranspiration: Guidelines for computing crop water requirements. FAO Irrigation and Drainage Paper 56. FAO, Rome. https://www.fao.org/4/x0490e/x0490e00.htm

Aphalo PJ. 2026. ggpmisc: Miscellaneous extensions to ’ggplot2’. R package version 1.0.0.9000. https://docs.r4photobiology.info/ggpmisc/

Aphalo PJ, Sadras VO. 2022. Explaining preemptive acclimation by linking information to plant phenotype. Journal of Experimental Botany 73: 5213–5234. 10.1093/jxb/erab537

Auvinen P, Chang W, Holm L, Jääskeläinen M, Khazaei H, Laine PK, Paulin L, Salgado M, Stoddard FL, Tanskanen J, Törönen P, Schulman AH. 2023. A faba bean pan-genome for advancing sustainable protein security. Legume Perspectives 24: 7–9. https://www.legumesociety.org/wp-content/uploads/2024/01/legum_perspect_24.pdf

Battache M, Lebrun M-H, Sakai K, Soudière O, Cambon F, Langin T, Saintenac C. 2022. Blocked at the stomatal gate, a key step of wheat *Stb16q*-mediated resistance to *Zymoseptoria tritici*. Frontiers in Plant Science 13: 921074. 10.3389/fpls.2022.921074

Bradford KJ. 1983. Water relations and growth of the *flacca* tomato mutant in relation to abscisic acid. Plant Physiology 72: 251–255. 10.1104/pp.72.1.251

Buckley TN. 2019. How do stomata respond to water status? New Phytologist 224: 21–36. 10.1111/nph.15899

Cowan IR, Farquhar GD. 1977. Stomatal functions in relation to leaf metabolism and environment. In: Jennings DH, ed. Integration of Activity in Higher Plants. Cambridge: Cambridge University Press, 471–501.

Darwin F. 1898. Observations on stomata. Philosophical Transactions of the Royal Society B: Biological Sciences 190: 531–621. 10.1098/rstb.1898.0009

Davies WJ. 1978. Some effects of abscisic acid and water stress on stomata of *Vicia faba* L. Journal of Experimental Botany 29: 175–182. 10.1093/jxb/29.1.175

Farquhar GD, Ehleringer JR, Hubick KT. 1989. Carbon isotope discrimination and photosynthesis. Annual Review of Plant Physiology and Plant Molecular Biology 40: 503–537. 10.1146/annurev.pp.40.060189.002443

Fischer RA. 1968. Stomatal opening: Role of potassium uptake by guard cells. Science 160: 784–785. 10.1126/science.160.3829.784

Frechilla S, Talbott LD, Zeiger E. 2004. The blue light-specific response of *Vicia faba* stomata acclimates to growth environment. Plant and Cell Physiology 45: 1709–1714. 10.1093/pcp/pch197

Hetherington A, Woodward F. 2003. The role of stomata in sensing and driving environmental change. Nature 424: 901–908. 10.1038/nature01843

Hsu PK, Dubeaux G, Takahashi Y, Schroeder JI. 2021. Signaling mechanisms in abscisic acid-mediated stomatal closure. The Plant Journal 105: 307–321. 10.1111/tpj.15067

Iwai S, Shimomura N, Nakashima A, Etoh T. 2003. New fava bean guard cell signaling mutant impaired in ABA-induced stomatal closure. Plant and Cell Physiology 44: 909–913. 10.1093/pcp/pcg116

Jones HG. 1987. Breeding for Stomatal Characters. In: Zeiger E, Farquhar GD, Cowan IR, eds. Stomatal Function. Stanford University Press, 431–443.

Jones HG. 1999. Use of thermography for quantitative studies of spatial and temporal variation of stomatal conductance over leaf surfaces. Plant, Cell & Environment 22: 1043–1055. 10.1046/j.1365-3040.1999.00468.x

Khan HR, Link W, Hocking TJ, Stoddard FL. 2007. Evaluation of physiological traits for improving drought tolerance in faba bean (*Vicia faba* L.). Plant and Soil 292: 205–217. 10.1007/s11104-007-9217-5

Khazaei H, Carlson-Nilsson U, Schulman AH. 2024. The Jan Sjödin faba bean mutant collection: morphological and molecular characterization. Hereditas 161: 37. 10.1186/s41065-024-00339-7

Khazaei H, Link W, Street K, Stoddard FL. 2018. ILB 938, a valuable faba bean (*Vicia faba* L.) accession. Plant Genetic Resources 16: 478–482. 10.1017/S1479262118000205

Khazaei H, O’Sullivan DM, Sillanpää MJ, Stoddard FL. 2014. Use of synteny to identify candidate genes underlying QTL controlling stomatal traits in faba bean (*Vicia faba* L.). Theoretical and Applied Genetics 127: 2371–2385. 10.1007/s00122-014-2383-y

Khazaei H, Street K, Santanen A, Bari A, Stoddard FL. 2013. Do faba bean (*Vicia faba* L.) accessions from environments with contrasting seasonal moisture availabilities differ in stomatal characteristics and related traits? Genetic Resources and Crop Evolution 60: 2343–2357. 10.1007/s10722-013-0002-4

Khazaei H, Wach D, Pecio A, Vandenberg A, Stoddard FL. 2019. Genetic analysis of photosynthesis-related traits in faba bean (*Vicia faba*) for crop improvement. Plant Breeding 138: 761–769. 10.1111/pbr.12716

Kusumi K, Hirotsuka S, Kumamaru T, Iba K. 2012. Increased leaf photosynthesis caused by elevated stomatal conductance in a rice mutant deficient in SLAC1, a guard cell anion channel protein. Journal of Experimental Botany 63: 5635–5644. 10.1093/jxb/ers216

Lawson T, Vialet-Chabrand S. 2019. Speedy stomata, photosynthesis and plant water use efficiency. New Phytologist 221: 93–98. 10.1111/nph.15330

McAdam SAM, Sussmilch FC, Brodribb TJ, Ross JJ. 2015. Molecular characterization of a mutation affecting abscisic acid biosynthesis and consequently stomatal responses to humidity in an agriculturally important species. AoB Plants 7: plv091. 10.1093/aobpla/plv091

Melotto M, Underwood W, Koczan J, Nomura K, He SY. 2006. Plant stomata function in innate immunity against bacterial invasion. Cell 126: 969–980. 10.1016/j.cell.2006.06.054

Miguez F. 2025. nlraa: Nonlinear Regression for Agricultural Applications. 10.32614/CRAN.package.nlraa

Monteith JL, Unsworth MH. 2007. Principles of Environmental Physics. 3rd edn. Amsterdam, The Netherlands: Academic Press.

Mott KA, Peak D. 2018. Effects of the mesophyll on stomatal responses in amphistomatous leaves. Plant, Cell & Environment 41: 2835–2843. 10.1111/pce.13411

Muktadir MA, Merchant A, Sadeque A, Tanveer M, Adhikari KN, Huang L. 2022. Carbon isotope and soluble metabolites reflect physiological status among contrasting faba bean genotypes in response to water deficit. Frontiers in Plant Science 13: 955406. 10.3389/fpls.2022.955406

Passioura JB. 2006. Increasing crop productivity when water is scarce—from breeding to field management. Agricultural Water Management 80: 176–196. 10.1016/j.agwat.2005.07.012

Pinheiro J, Bates D, R Core Team. 2026. nlme: Linear and Nonlinear Mixed Effects Models (R package version 3.1-172). 10.32614/CRAN.package.nlme

R Core Team. 2026. R: A Language and Environment for Statistical Computing. R Foundation for Statistical Computing, Vienna, Austria. 10.32614/R.manuals

Ramos RN, Zhang N, Lauff DB, Valenzuela-Riffo F, Figueroa CR, Martin GB, Pombo MA, Rosli HG. 2023. Loss-of-function mutations in *WRKY22* and *WRKY25* impair stomatal- mediated immunity and PTI and ETI responses against *Pseudomonas syringae* pv. *tomato*. Plant Molecular Biology 112: 161–177. 10.1007/s11103-023-01358-0

Raskin I, Ladyman JAR. 1988. Isolation and characterization of a barley mutant with abscisic-acid-insensitive stomata. Planta 173: 73–78. 10.1007/BF00394490

Ribichich KF, Chiozza M, Ávalos-Britez S, Cabello JV, Arce AL, Watson G, Arias C, Portapila M, Trucco F, Otegui ME, Chan RL. 2020. Successful field performance in warm and dry environments of soybean expressing the sunflower transcription factor HB4. Journal of Experimental Botany 71: 3142–3156. 10.1093/jxb/eraa064

Shapiguzov A, Punkkinen M, Laine T, Engström S, Aphalo PJ, Khazaei H. 2026. Linking stomatal function with photosynthetic light reactions and stress response in faba bean. Environmental and Experimental Botany 241: 106290. 10.1016/j.envexpbot.2025.106290

Still C, Powell R, Aubrecht D, Kim Y, Helliker B, Roberts D, Richardson AD, Goulden M. 2019. Thermal imaging in plant and ecosystem ecology: applications and challenges. Ecosphere 10: e02768. 10.1002/ecs2.2768

Tal M. 1966. Abnormal stomatal behavior in wilty mutants of tomato. Plant Physiology 41: 1387–1391. 10.1104/pp.41.8.1387

Tardieu F, Davies WJ. 1992. Stomatal response to abscisic acid is a function of current plant water status. Plant Physiology 98: 540–545. 10.1104/pp.98.2.540

Wickham H. 2016. ggplot2: Elegant Graphics for Data Analysis. Springer-Verlag New York, USA. 10.1007/978-3-319-24277-4

Wilkinson S, Davies WJ. 2010. Drought, ozone, ABA and ethylene: new insights from cell to plant to community. Plant, Cell & Environment 33: 510–525. 10.1111/j.1365-3040.2009.02052.x

Yera R, Davis S, Frazer J, Tallman G. 1986. Responses of adaxial and abaxial stomata of normally oriented and inverted leaves of *Vicia faba* L. to light. Plant Physiology 82: 384–389. 10.1104/pp.82.2.384

