## Supplemental Figures S1-S3 for "A faba bean mutant with elevated stomatal conductance and increased stomatal opening"

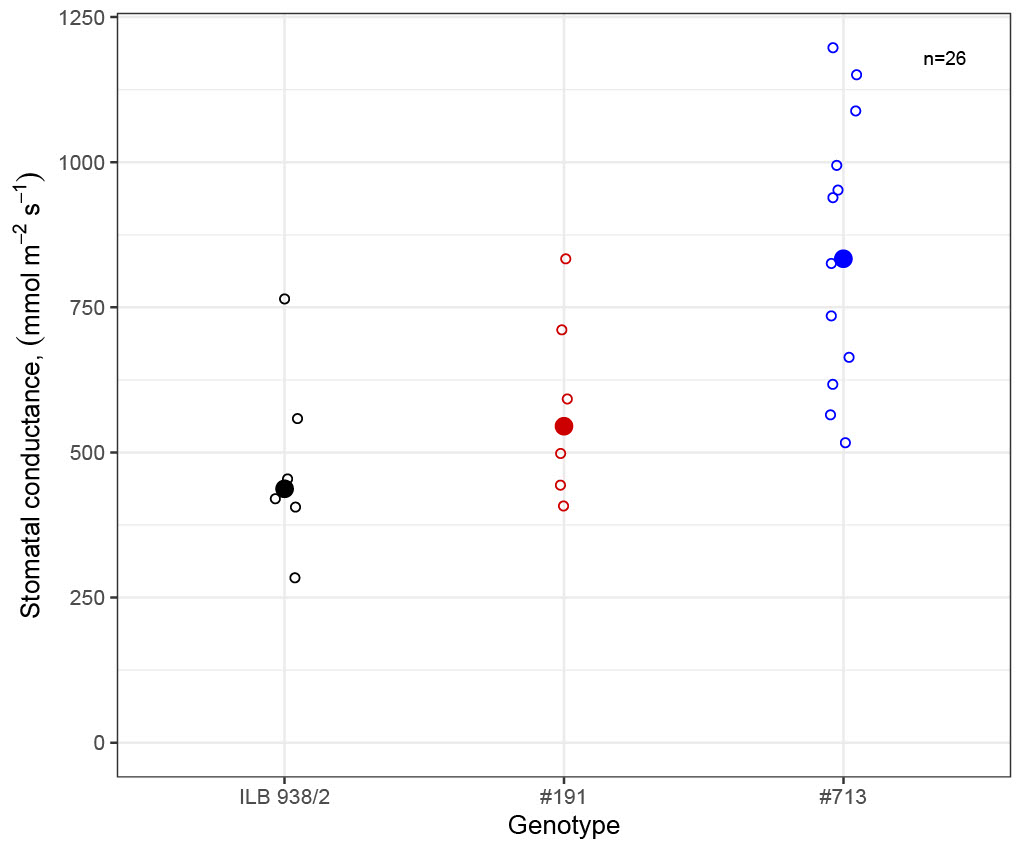
**Figure S1.** Stomatal conductance of genotypes #713, #191, and ILB 938/2 under controlled growing conditions (Experiment 1). Open circles are individual observations and filled circles are medians.

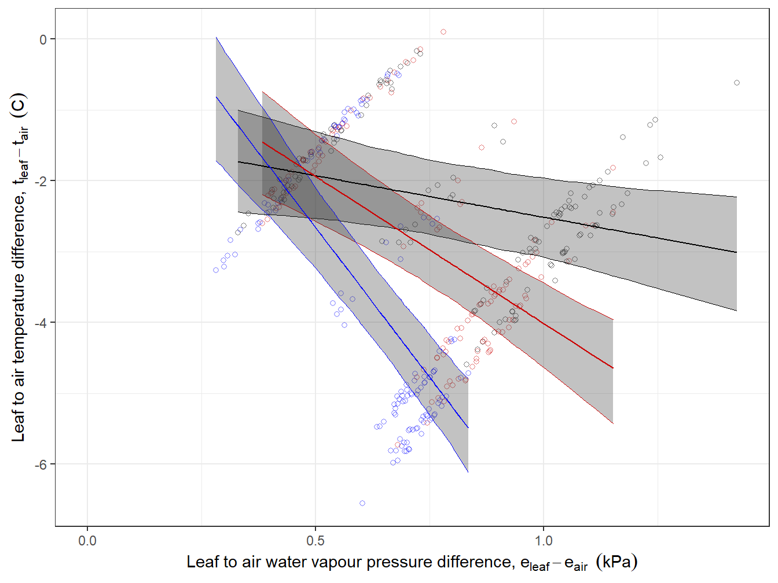

**Figure S2.** Leaf to air temperature difference plotted against leaf-to-air vapour pressure difference during daytime. Leaf temperatures were measured by thermal imaging in darkness in a controlled-environment phenotyping facility (Experiment 2). Lines show fitted linear mixed-effects models; bands indicate 95% confidence limits obtained by bootstrapping. Primary data for leaf temperature and ambient conditions are provided in Table S1.

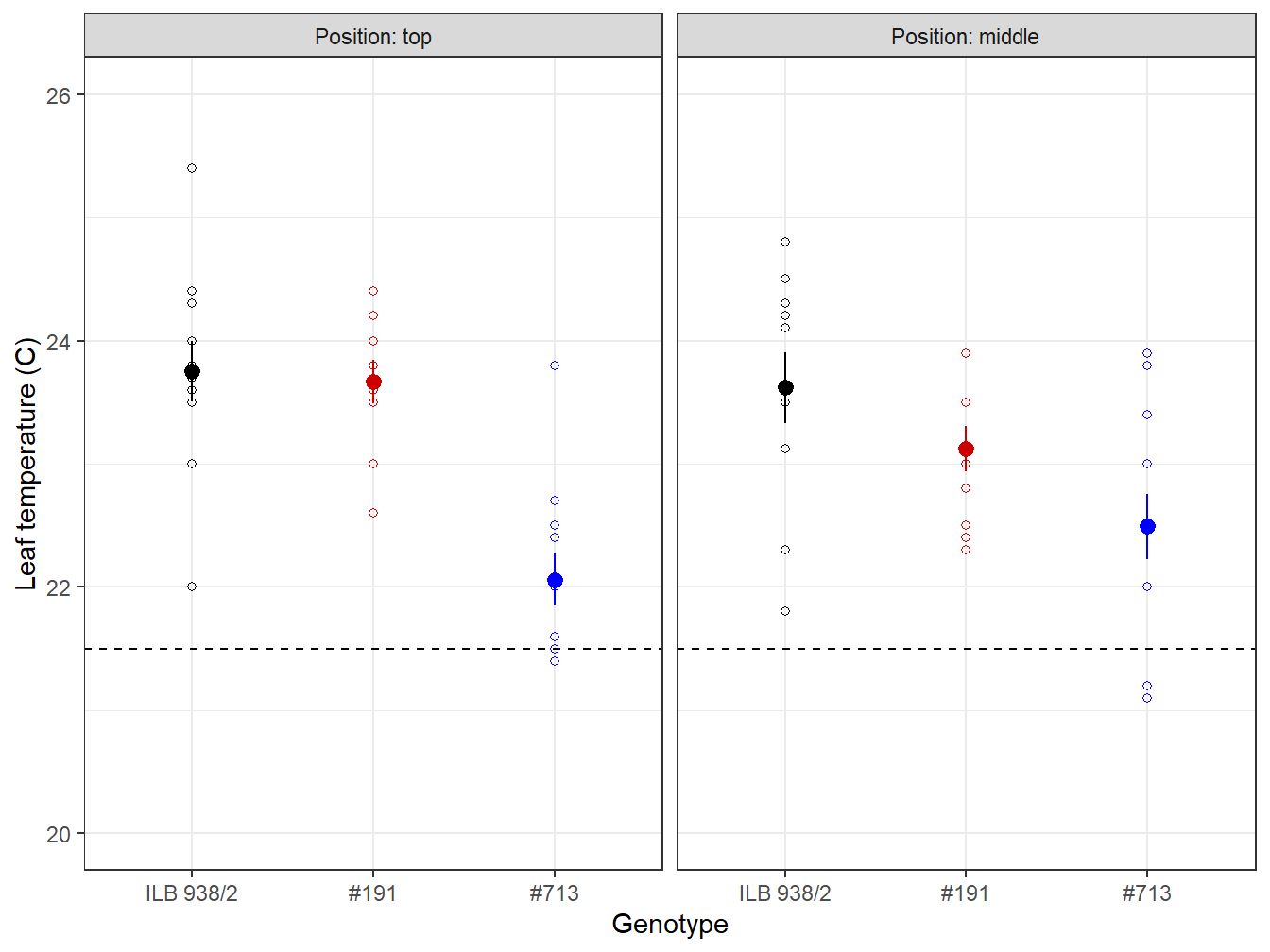
**Figure S3.** Leaf temperature difference measured in the light at two different leaf positions: the youngest fully expanded leaf and a leaf two nodes below. Solid points indicate means and error bars standard errors of data from Experiment 2.
